# SCALER: A Unified Generative Framework for Virtual Embryo Modeling from Cell States to Tissue Organization

**DOI:** 10.64898/2026.12.09.772128

**Authors:** IterMIX Labs Team, Chenlong Wang, Xindong Chen

## Abstract

Virtual embryo modeling aims to reconstruct and predict cell-state dynamics, changes in cell population composition, and the morphogenesis of tissues and organs within a unified computational framework spanning molecular, cellular, tissue, and organ scales. Whereas virtual cell modeling primarily focuses on cellular molecular states and their responses to perturbations, virtual embryo modeling further investigates how cellular dynamics are coordinated within multicellular systems to shape tissue organization and organ development. This extension from cellular molecular prediction to multiscale modeling of multicellular systems offers broader opportunities for understanding complex biological processes, elucidating disease mechanisms, and predicting the effects of drugs on tissues and organs.

In drug discovery and development, virtual embryos offer a promising avenue for investigating how drug-induced perturbations propagate across biological scales. By integrating human developmental atlases and drug exposure data, future virtual embryo models could identify drug-sensitive cell populations, susceptible tissues, and critical developmental windows, thereby informing drug screening, developmental toxicity assessment, and preclinical experimental design. However, the discrete and unpaired nature of developmental observations, coupled with the scarcity of perturbation data, poses substantial challenges to learning continuous developmental dynamics and generalizing to unseen biological conditions.

Here, we introduce **SCALER (Shared Conditional Architecture for Latent Evolution and Reconstruction)**, a unified generative framework for virtual embryos that integrates the modeling of embryonic development and responses to genetic perturbations across time, space, and biological scales. SCALER outperformed all baseline methods in aggregate across multiple prediction tasks and ranked first on the provisional leaderboard of the 2026 Virtual Embryo Challenge (VEC 2026). This work provides a methodological foundation for extending virtual cell modeling to the spatiotemporal dynamics of developing multicellular systems.

## 1. Introduction

Embryonic development involves coordinated changes in gene expression, cell states and cellular composition that collectively shape the spatial organization of tissues and organs. Understanding how these processes unfold over time and across biological scales remains a central challenge in developmental biology. Advances in single-cell sequencing and spatial transcriptomics have enabled the construction of increasingly detailed developmental atlases, revealing cellular diversity, transcriptional dynamics and spatial patterns of gene expression during embryogenesis [6, 8, 31, 32]. However, these atlases remain largely descriptive, capturing biological states at discrete developmental stages without directly predicting how these states change at unobserved stages or in response to novel perturbations. Virtual embryo modeling seeks to bridge this gap by transforming descriptive developmental data into predictive computational models of cell population dynamics and spatial tissue organization [7].

Virtual cell modeling provides a conceptual and methodological foundation for virtual embryo modeling by enabling the prediction of cellular molecular states and their responses to biological perturbations [4, 44]. Extending this capability to developing multicellular systems requires an understanding of how molecular changes, cell-state transitions and shifts in cellular composition are coordinated across space and time. This extension is particularly relevant to drug discovery and development, as the effects of drug-induced perturbations can extend beyond individual cells to influence tissue morphogenesis and organ development. Human developmental atlases, combined with drug exposure data, could enable virtual embryo models to characterize how drug sensitivity varies across cell populations, tissues and developmental stages. Such predictions could help elucidate drug action during development and inform developmental toxicity assessment and preclinical experimental design.

Recent advances in computational biology have provided complementary approaches to virtual embryo modeling. Methods such as STATE, CellFlow, PIE and STACK have expanded the ability to predict transcriptional responses and population-level changes across diverse biological contexts and perturbations [1, 15, 22, 43]. Optimal transport and continuous-time dynamical models offer complementary approaches to inferring cellular state transitions from measurements collected at discrete developmental stages [23, 37, 41]. Qiu et al. further advanced the modeling of cellular dynamics and spatial tissue organization by developing Dynamo to reconstruct continuous transcriptomic vector fields from RNA velocity estimates and Spateo to enable three-dimensional (3D) tissue reconstruction and quantitative morphometric analysis using spatial transcriptomic data [33, 34]. Despite these advances, integrating developmental dynamics, spatial tissue organization and genetic perturbation responses within a unified predictive framework remains an open challenge.

Extending cellular state prediction to embryonic development presents three major computational challenges. First, developmental atlases typically comprise measurements from different embryos sampled at discrete developmental stages, without direct cell-to-cell correspondence across stages. Models must therefore infer developmental changes in cell population distributions from unpaired observations rather than directly observed single-cell trajectories. Second, molecular states and spatial organization are intrinsically linked during tissue development. Agreement in gene expression distributions, cell-state proportions and overall tissue morphology does not necessarily imply accurate spatial organization of molecularly defined cell states. Predicting tissue organization therefore requires modeling the joint distribution of gene expression and cellular positions. Third, heterogeneity in gene panels, measurement modalities, developmental stages and perturbation conditions complicates the design of a shared architecture across prediction tasks. Together, these challenges motivate a conditional generative framework capable of learning changes in cell populations while accommodating task-specific biological conditions and prediction targets.

Here we introduce the Shared Conditional Architecture for Latent Evolution and Reconstruction (SCALER), a unified generative framework for virtual embryo modeling (Figure 1). SCALER combines optimal transport and conditional flow matching to learn condition-dependent changes in cell-state distributions from unpaired cell populations. A shared Transformer backbone is jointly trained across four prediction branches. Branch-specific input adapters and prediction heads accommodate heterogeneous measurement modalities and output spaces. This architecture supports three prediction tasks: temporal extrapolation of embryonic gene expression (T1), spatiotemporal interpolation and extrapolation of tissue organization (T2), and prediction of cellular responses to genetic perturbations (T3). For T3, SCALER predicts cellular responses to gene knockout (KO) from wild-type (WT) reference populations. For spatial prediction tasks, SCALER jointly generates gene expression profiles and corresponding 3D cell coordinates, incorporating training objectives that capture both population-level distributions and the spatial organization of molecular states. Where applicable, SCALER reconstructs gene expression relative to measured source-cell profiles, anchoring predicted transcriptional changes to the biological context of the reference population (Figure 2).

**Figure 1.**
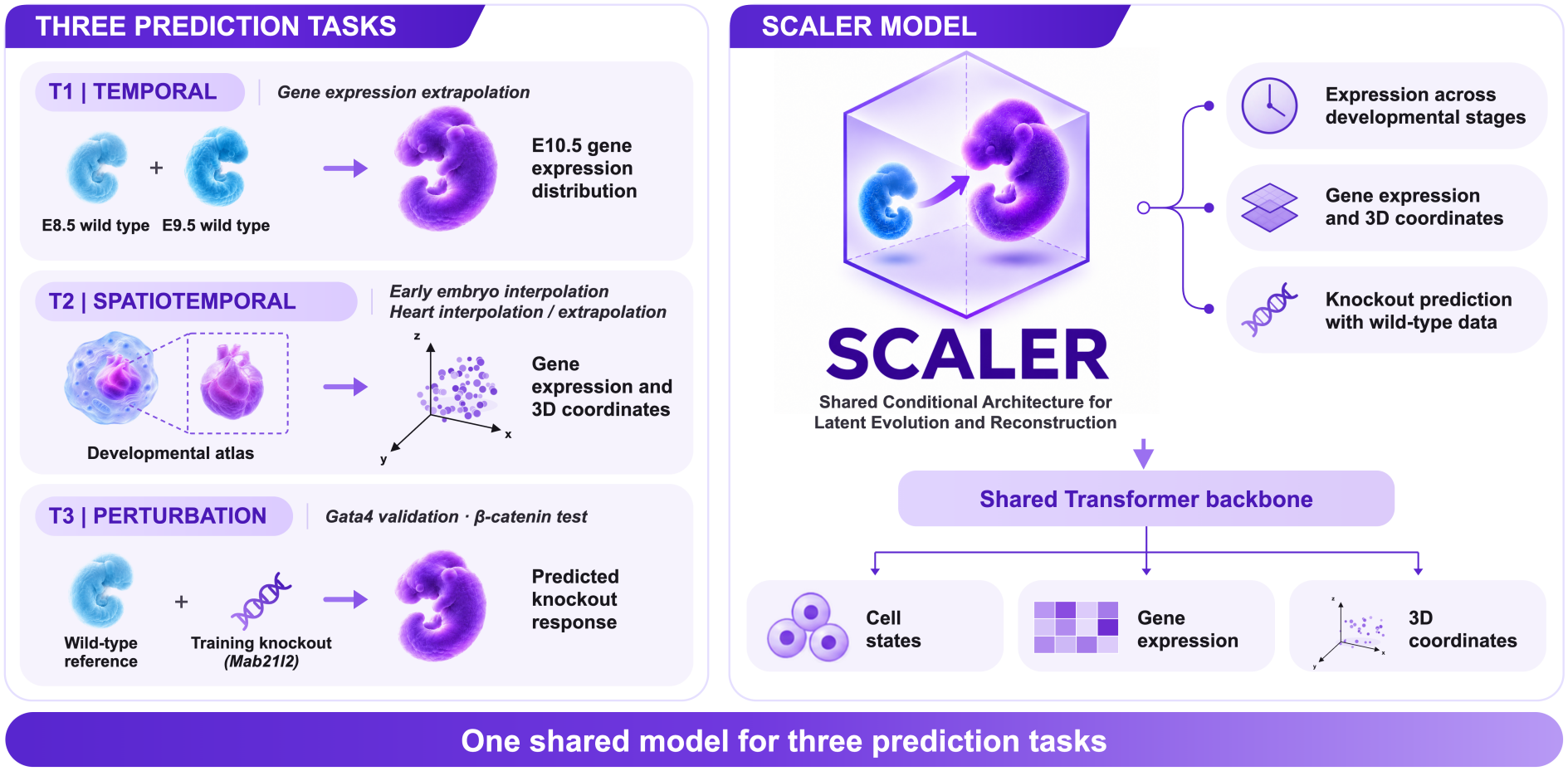
VEC 2026 tasks and the SCALER architecture. The schematic shows how the branches for temporal gene expression extrapolation (T1), spatiotemporal prediction (T2), and knockout (KO) response prediction (T3) share a Transformer backbone.

**Figure 2.**
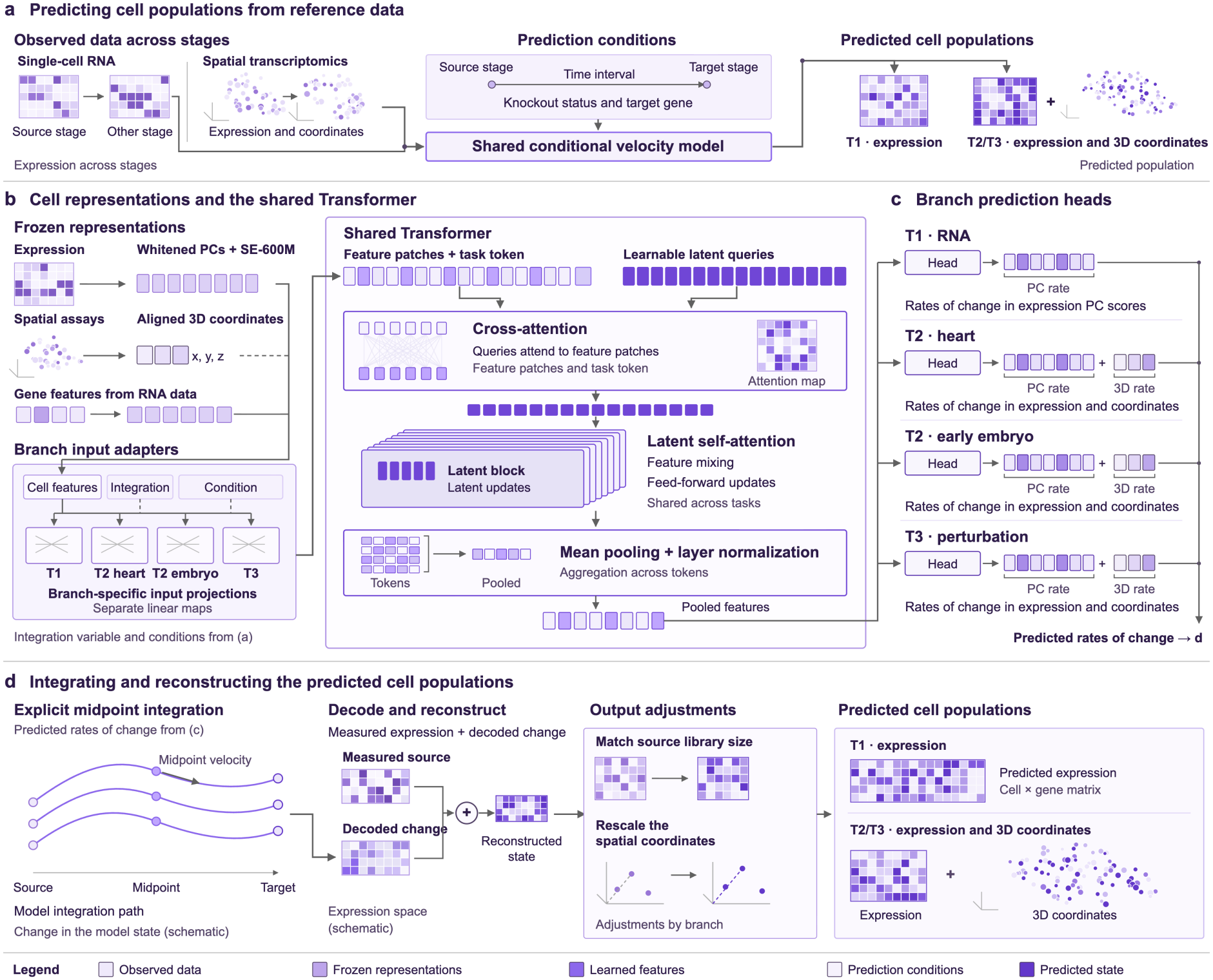
SCALER overview. **a**, Reference cells and query conditions. **b**, Branch-specific input adapters and the shared Transformer. **c**, Velocity heads for gene expression and, in the spatial branches, cell coordinates. **d**, Numerical integration, expression reconstruction, and postprocessing.

We evaluated SCALER across five held-out conditions spanning temporal gene expression extrapolation, spatiotemporal prediction of embryonic and cardiac development, and genetic perturbation responses. SCALER outperformed all five competing methods in every condition, achieving a mean aggregate score of 217.19/300 across three training seeds and surpassing the strongest baseline, STATE, by 80.15 points (Figure 3). SCALER also improved the prediction of tissue morphology and local spatial gene expression patterns. In the 2026 Virtual Embryo Challenge (VEC 2026), our team ranked first on the provisional leaderboard with an aggregate score of 248.00/300, as recorded on 26 November 2026. Together, these results demonstrate the effectiveness of a unified generative framework for predicting embryonic development and genetic perturbation responses across molecular, cellular and tissue scales.

**Figure 3.**
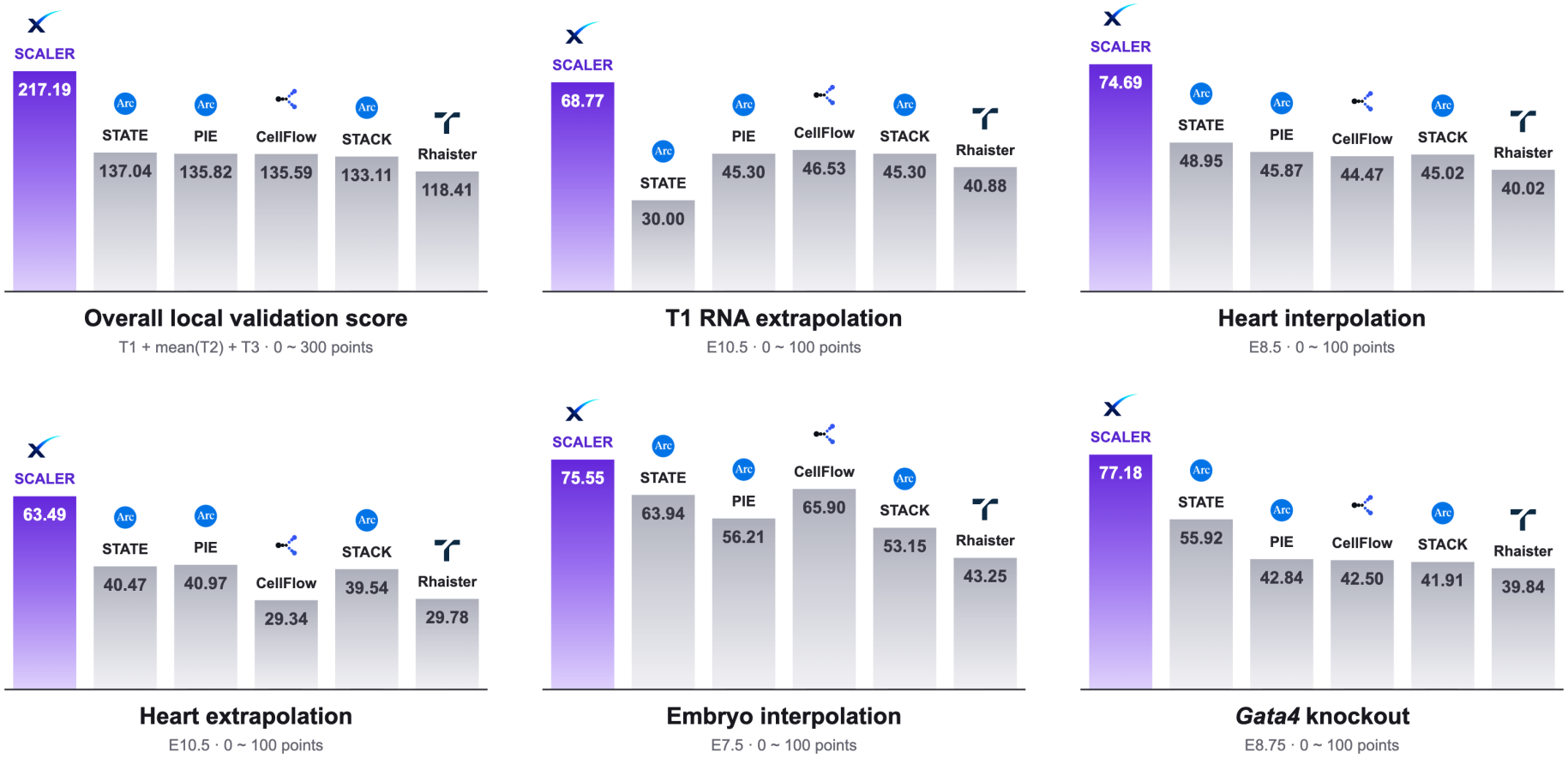
Predictive performance of SCALER across virtual embryo prediction tasks. Panels show aggregate and condition scores for embryonic gene expression extrapolation, cardiac interpolation and extrapolation, early-embryo interpolation and prediction of the *Gata4* KO response. Bars show means across three training seeds for SCALER (purple) and five comparison methods (gray). The sample standard deviations of the aggregate scores were 0.18 points for SCALER and 1.61 points for STATE.

## 2. Related work

Virtual embryo modeling draws on complementary advances in cellular perturbation prediction, representation learning, developmental dynamics and spatial transcriptomics. Whereas virtual cell modeling focuses on predicting cellular molecular states and their responses to perturbations [4, 44], virtual embryo modeling extends this objective to developing multicellular systems by integrating molecular and spatial information to predict cell population dynamics and tissue organization [7]. Despite substantial progress in these research areas, integrating their complementary capabilities into a unified predictive framework that accommodates heterogeneous measurement modalities and supports prediction across developmental stages, tissue contexts and genetic perturbation conditions remains a major challenge.

### 2.1. Generative modeling of cellular states and perturbation responses

Predicting cellular responses to biological perturbations is a central objective of virtual cell modeling. Because single-cell transcriptomic measurements typically require destructive sampling, control and perturbed cell populations are profiled independently, without direct correspondence between individual cells. Computational models must therefore infer perturbation-induced changes from unpaired observations while accounting for heterogeneous cellular responses and shifts in population composition that may be obscured by population averages.

Early generative approaches established the feasibility of perturbation response prediction through latent representations and distributional mappings. scGen combines variational autoencoders with latent-space arithmetic to model perturbation effects and transfer transcriptional responses across cell types [28]. CellOT employs neural optimal transport to learn mappings between unpaired control and perturbed cell populations, enabling the prediction of heterogeneous responses conditioned on initial cellular states [5]. Subsequent work extended population-level prediction across experimental contexts and developmental settings. STATE employs a Transformer-based architecture to predict transcriptional responses across sets of cells, accounting for cellular heterogeneity within and across experimental contexts [1]. CellFlow uses conditional flow matching to generate cell-state distributions under diverse perturbations and has demonstrated the ability to predict transcriptional responses to genetic perturbations during zebrafish development at the whole-embryo scale [22]. Complementary approaches to cross-context prediction draw on gene relationships in GEARS [36], external biological knowledge in PIE [43], and reference-screen statistics and limited target-context measurements in Rhaister [38]. These advances provide a foundation for modeling condition-dependent changes in cell populations. Extending such capabilities to virtual embryos further requires accounting for the spatial organization of molecularly defined cell states during development.

### 2.2. Cellular representations and biological conditioning

Accurate modeling of cellular dynamics requires representations that capture cellular identity, transcriptional heterogeneity and biological context. Large-scale representation learning has established a foundation for modeling cellular states across diverse tissues, experimental conditions and biological processes [21].

Geneformer learns context-dependent gene representations from large collections of single-cell transcriptomes, enabling transfer learning and in silico analyses of gene perturbations [39]. scGPT uses generative Transformer-based pretraining to learn gene and cell representations for downstream applications, including cell type annotation, data integration and perturbation response prediction [10]. STATE separates cellular representation learning from perturbation response prediction through two complementary components. State Embedding (SE) encodes individual cells, and State Transition predicts perturbation responses across cell populations [1]. Tabula further extends single-cell representation learning by integrating tabular self-supervised learning with federated learning for privacy-preserving pretraining [13].

Beyond individual cell representations, population-level information provides additional context for interpreting and predicting cellular states. STACK employs in-context learning to condition the prediction of query-cell transcriptional states on reference cell populations [15]. CellOS incorporates both within-cell expression patterns and gene-specific expression statistics estimated from its pretraining corpus [48]. These approaches highlight the importance of considering cellular states in relation to their broader biological and experimental contexts.

Virtual embryo modeling introduces additional challenges arising from differences in gene coverage, measurement modalities, tissue identity and spatial resolution across developmental datasets. A unified predictive framework must therefore accommodate assay-specific input and output spaces while incorporating biological conditions such as developmental stage, tissue context and genetic perturbation. To this end, SCALER employs the pretrained SE-600M encoder with frozen parameters to obtain source-cell representations and integrates these representations with task-specific features and biological conditioning variables within a shared predictive architecture.

### 2.3. Spatiotemporal modeling of embryonic development

Developmental atlases provide an increasingly detailed view of cellular diversity and tissue organization during embryogenesis. Large-scale single-cell transcriptomic studies have characterized cellular differentiation from gastrulation through organogenesis and across prenatal development in mice [6, 31, 32]. Advances in spatial transcriptomics, including Stereo-seq, have enabled the construction of spatially resolved developmental atlases of mouse and human embryos [8, 30]. Live imaging has further enabled direct observation of cell migration, division and tissue morphogenesis during postimplantation development [29]. Collectively, these resources provide a rich experimental foundation for computational modeling of embryogenesis across biological scales.

Inferring continuous developmental dynamics from discrete molecular measurements remains a fundamental computational challenge. Waddington-OT uses optimal transport to establish probabilistic correspondences between cell populations sampled at successive time points, enabling the inference of developmental relationships from unpaired transcriptomic observations [37]. TrajectoryNet integrates continuous normalizing flows with dynamic optimal transport to model transitions between time-dependent cellular distributions [41]. RNA velocity estimates local directions of transcriptional change from RNA processing kinetics [24], whereas Dynamo reconstructs continuous transcriptomic vector fields to characterize cell-state dynamics [33, 47]. More recently, Navigo has combined population-level flow matching with molecular-level RNA kinetics to learn developmental dynamics in mouse embryos and predict transcriptional responses to genetic perturbations [16].

Spatial modeling complements these approaches by linking cellular molecular states to tissue architecture. Tangram maps dissociated single-cell transcriptomic profiles onto spatially resolved tissue measurements [3], whereas PASTE aligns adjacent tissue sections by jointly considering transcriptional similarity and spatial relationships [46]. The moscot framework extends optimal transport to large-scale multimodal single-cell datasets, supporting the inference of cellular relationships across time and space [23]. Spateo integrates 3D tissue reconstruction, quantitative morphometrics and spatiotemporal modeling. Its morphometric vector fields relate inferred cell migration and tissue morphogenesis to spatial molecular measurements [34].

Trajectory inference, spatial mapping, tissue reconstruction and generative prediction of unobserved tissue states address distinct questions about embryonic development. Predicting tissue organization at an unobserved developmental stage requires estimating the joint distribution of cellular transcriptional states and spatial positions. Predicted populations can match measured expression distributions and overall tissue morphology while placing molecularly defined cell states in different regions of the tissue.

Recent perspectives on virtual embryo modeling emphasize the integration of molecular, cellular and tissue-level information within predictive computational models of embryogenesis [7]. Building on advances in developmental dynamics and spatial modeling, SCALER addresses this objective by jointly generating gene expression profiles and corresponding 3D cell coordinates from reference populations, enabling spatiotemporal interpolation and extrapolation of developing tissues.

### 2.4. SCALER for virtual embryos

Recent advances in cellular representation learning, perturbation response prediction and spatiotemporal modeling provide complementary methodological foundations for virtual embryos. Building on these advances, SCALER integrates cellular dynamics and spatial tissue organization within a unified generative framework, supported by three key methodological components.

#### Unified conditional generative architecture

SCALER integrates temporal extrapolation of embryonic gene expression, spatiotemporal interpolation and extrapolation of tissue development, and prediction of genetic perturbation responses within a unified generative framework. A shared Transformer backbone is jointly optimized across four prediction branches, with branch-specific input adapters and prediction heads accommodating heterogeneous measurement modalities, gene panels and prediction targets.

#### Learning population dynamics from unpaired observations

SCALER combines optimal transport and conditional flow matching to learn condition-dependent changes in cell population distributions [25, 40]. Probabilistic couplings between source and target populations support learning from unpaired developmental measurements. Where applicable, source-relative reconstruction generates target expression profiles by adding predicted transcriptional changes to measured source-cell profiles.

#### Joint prediction of molecular states and spatial organization

For spatial prediction tasks, SCALER jointly generates single-cell gene expression profiles and corresponding 3D coordinates. Its training objectives account for cell population distributions, tissue geometry and local spatial patterns of gene expression, to capture relationships between molecular states and tissue organization.

By integrating these capabilities within a shared architecture, SCALER extends cellular state prediction to the joint modeling of cell population dynamics and spatial tissue organization during embryonic development and in response to genetic perturbations.

## 3. Results

### 3.1. Datasets and evaluation settings

We evaluated SCALER using mouse embryonic datasets from VEC 2026, comprising 590,352 cell records spanning embryonic days E6.75–E10.5 [14]. These datasets include RNA profiles from single-cell multiome assays and 3D spatial transcriptomic measurements of developing hearts and early embryos. The spatial measurements were generated using multiplexed error-robust fluorescence in situ hybridization (MERFISH). Five held-out conditions span the three prediction tasks (T1–T3). Figure 4 summarizes the developmental stages, task-specific reference and target conditions, and training and validation splits. Measured target populations were used exclusively for performance evaluation.

**Figure 4.**
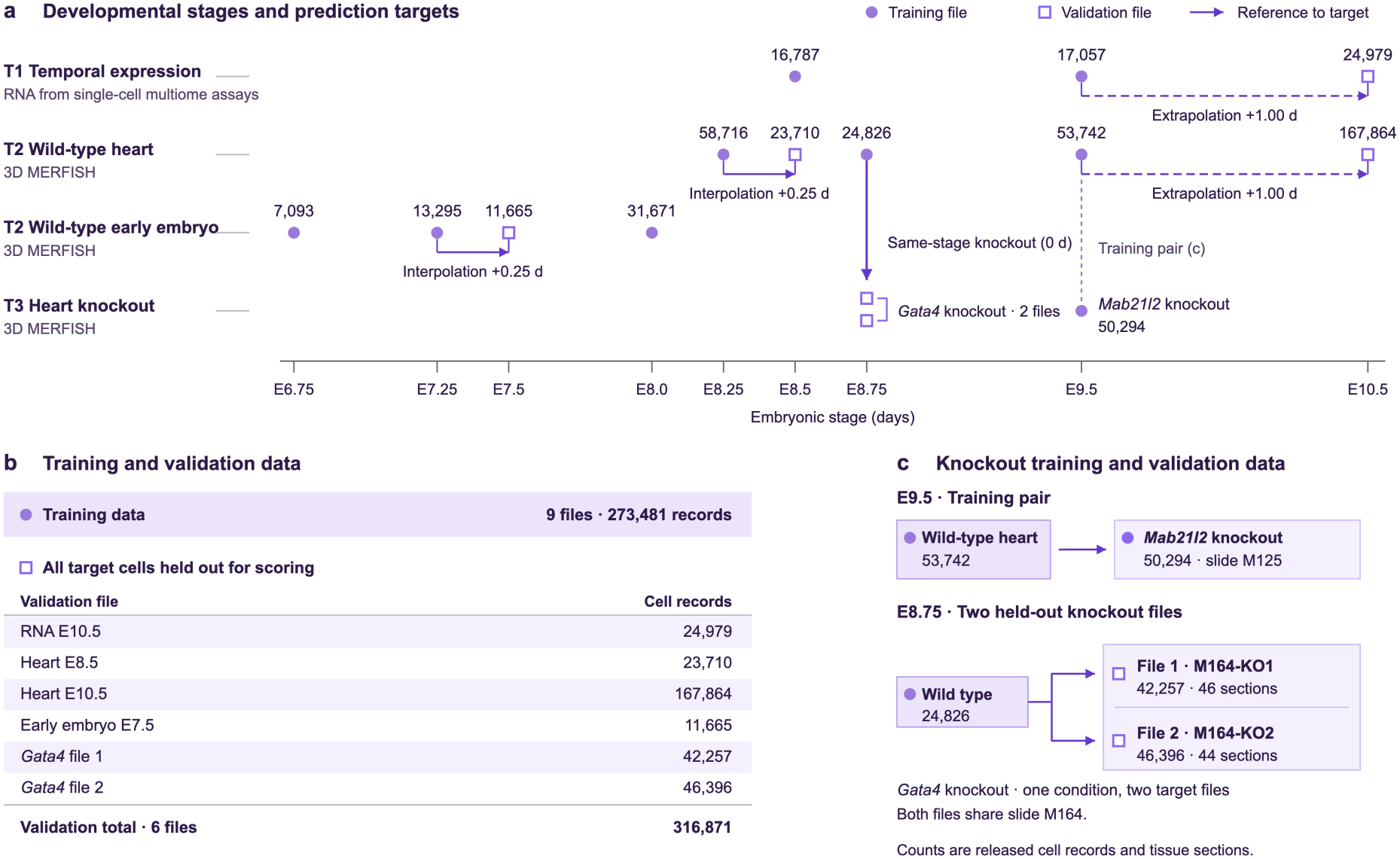
Developmental datasets and evaluation settings. **a**, Developmental timelines and task-specific reference and target conditions. Circles and squares represent training and validation data files, respectively. **b**, Distribution of cell records across datasets. **c**, Experimental conditions for genetic perturbation response prediction, including training, reference and validation populations. MERFISH, multiplexed error-robust fluorescence in situ hybridization.

We used 177,667 cell records from seven external WT mouse RNA datasets to fine-tune the T1 branch. All spatial prediction branches were trained exclusively on VEC 2026 data. Section 5.2 describes the datasets and task-specific reference conditions.

### 3.2. Predictive performance across tasks

We benchmarked SCALER against five existing methods (STATE [1], PIE [43], CellFlow [22], STACK [15] and Rhaister [38]) across five held-out conditions from VEC 2026. All methods were evaluated against the same measured target populations using identical gene sets and scoring rules. The metrics assessed gene expression distributions, transcriptional responses and, where applicable, spatial tissue organization (Section 5.7). Scores are reported as means across three training seeds.

SCALER achieved a mean aggregate score of 217.19/300 in the local evaluation, surpassing the strongest baseline, STATE (137.04/300), by 80.15 points (Figure 3). Its mean score was the highest among the six methods in each of the five held-out conditions.

Temporal extrapolation of embryonic gene expression to E10.5 yielded a score of 68.77. For cardiac development, the scores were 74.69 for interpolation at E8.5 and 63.49 for extrapolation to E10.5. SCALER scored 75.55 for early-embryo interpolation at E7.5 and 77.18 for predicting the *Gata4* KO response in the E8.75 heart. Together, these results show that a unified generative framework can predict developmental changes in gene expression and spatial tissue organization, as well as population-level transcriptional responses to genetic perturbation.

### 3.3. Molecular and spatial prediction

We examined calibrated scores for individual metrics, including maximum mean discrepancy (MMD), across the five held-out conditions to assess gene expression distributions, transcriptional responses and, where applicable, spatial tissue organization (Figure 5).

**Figure 5.**
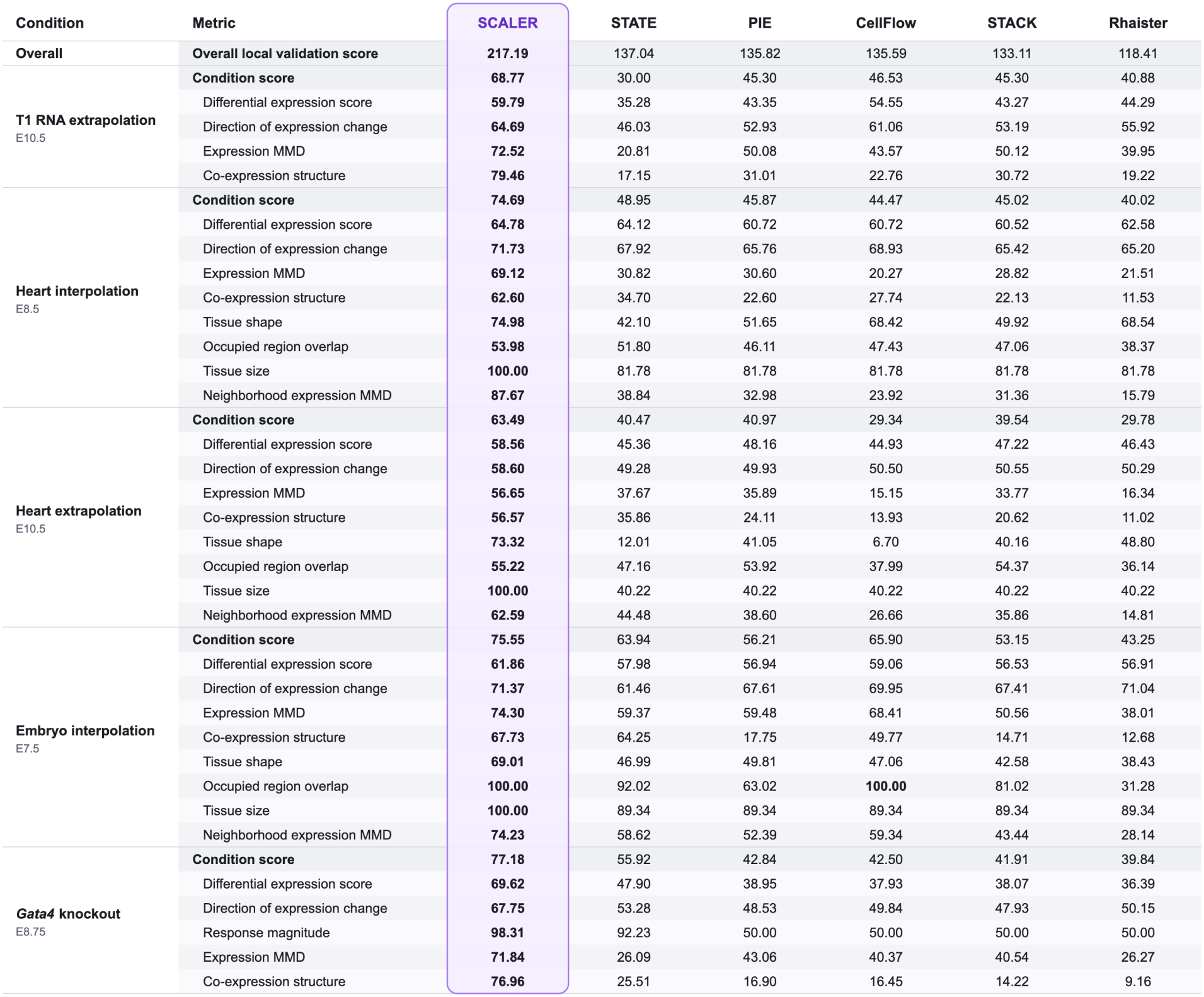
Molecular and spatial predictive performance of SCALER. Rows show aggregate, condition and individual calibrated metric scores across five held-out conditions. Columns represent methods. Purple shading identifies SCALER, and bold values mark the highest score in each row, including ties.

For temporal extrapolation of embryonic gene expression to E10.5, SCALER scored 72.52 for the overall gene expression distribution and 79.46 for gene co-expression structure. The strongest baselines for these metrics were STACK (50.12) and PIE (31.01), respectively. SCALER also ranked first for differential expression recovery (59.79). These results indicate closer agreement with measured population-level expression patterns and co-expression structure.

In the spatiotemporal tasks, SCALER performed best on several measures of tissue geometry and local spatial gene expression. Its neighborhood expression scores were 87.67 for E8.5 cardiac interpolation and 62.59 for E10.5 cardiac extrapolation, compared with 38.84 and 44.48 for STATE, the strongest baseline on this metric. In both cardiac conditions, SCALER had the highest tissue shape score and reached the maximum calibrated tissue size score (100). For E7.5 early-embryo interpolation, SCALER ranked first for the overall gene expression distribution (74.30) and neighborhood expression (74.23).

For the E8.75 cardiac *Gata4* KO response, SCALER scored 69.62 for differential expression recovery, 98.31 for response magnitude and 76.96 for gene co-expression structure. The corresponding scores for STATE were 47.90, 92.23 and 25.51. These results indicate closer agreement with the measured population-level transcriptional response in this held-out condition.

Together, these results support the use of a unified generative framework to predict molecular states, cell population dynamics and spatial tissue organization during development, and to estimate population-level transcriptional responses to genetic perturbation.

### 3.4. 3D reconstruction of developing tissues

We compared predicted and measured 3D cell populations for interpolation of the early embryo at E7.5 and the developing heart at E8.5 (Figure 6). For each tissue, we examined its overall morphology and the spatial distribution of cells expressing a representative marker gene near the central plane.

**Figure 6.**
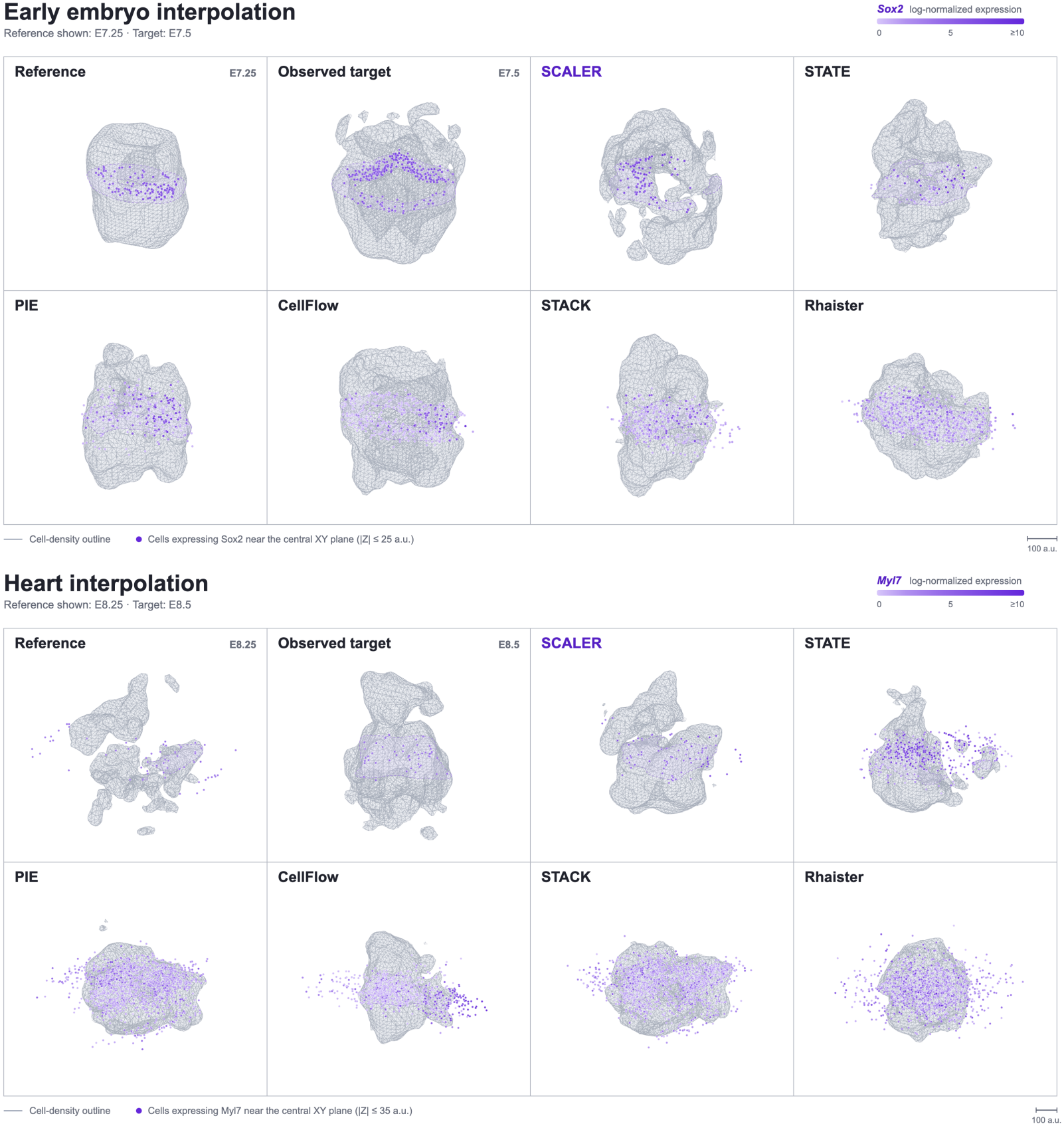
3D reconstruction of developing tissues and spatial gene expression. Predictions from SCALER and five baselines are shown alongside measurements at the earlier reference and target stages (E7.25 and E7.5 for the embryo, E8.25 and E8.5 for the heart). Gray meshes outline tissues. Purple points mark cells expressing *Sox2* or *Myl7* within 25 or 35 arbitrary units (a.u.) of the central XY plane, respectively. Color intensity encodes log-normalized expression and saturates at 10. Panels share a spatial scale within each tissue. Scale bars, 100 a.u.

Using reference populations at E7.25 and E8.0, SCALER reproduced broad features of the observed E7.5 embryonic morphology and regional *Sox2* expression patterns. Local differences in tissue geometry remained.

Predictions of the E8.5 heart from E8.25 and E8.75 reference populations captured features of the observed cardiac morphology and regional *Myl7* expression patterns.

These qualitative observations complement the quantitative assessment of tissue shape and neighborhood expression presented in Section 3.3. By jointly generating gene expression profiles and their corresponding 3D cell coordinates, SCALER links cell-level molecular state prediction to tissue-level reconstruction of spatial organization.

### 3.5. Performance refinement

Refinements to SCALER’s prediction and reconstruction procedures within its existing shared architecture yielded a relative improvement of approximately 10–15% in the aggregate score in our local evaluation, compared with an earlier version of these procedures. In the final phase of VEC 2026, submissions based on SCALER achieved an aggregate score of 248.00/300, ranking first on the provisional leaderboard as of 26 November 2026. The local results suggest that the unified generative framework can accommodate further refinements across virtual embryo prediction tasks.

## 4. Discussion

Virtual embryo modeling extends virtual cell prediction to the spatiotemporal organization of developing multicellular systems. Modeling embryogenesis requires linking changes in molecular states and cell population composition to the organization of tissues across developmental stages. SCALER integrates developmental dynamics, spatial tissue organization and genetic perturbation responses within a unified generative framework. Its performance across five held-out conditions supports the feasibility of using a shared architecture across these tasks. In the spatial tasks, joint prediction of gene expression and cell positions links molecular states to tissue organization. Performance was lower for cardiac extrapolation than for interpolation. The two conditions differed in both target stage and reference data, leaving the contribution of each factor unresolved.

Developmental atlases provide increasingly detailed maps of cellular diversity and tissue organization at sampled stages. Generative models can use these observations to predict cell population composition and spatial organization at developmental stages and under conditions held out from training. Integrating these predictions could help clarify how changes in cell populations relate to tissue morphogenesis, organ development and developmental abnormalities. Predicted changes in the spatial expression of marker genes could also guide the choice of developmental stages and tissue regions for independent measurements. As developmental datasets grow, the same approach could inform predictive models of tissues, organs and more complex multicellular systems.

Pharmacological perturbations can alter cell population composition, tissue organization and organ development as their effects propagate across biological scales. Virtual embryo models could help investigate how these effects arise in developing tissues. With appropriate human developmental atlases, drug exposure data and independent experimental validation, future models could help identify drug-sensitive cell populations, susceptible tissues and critical developmental windows. These predictions could generate testable hypotheses for drug candidate screening, developmental toxicity assessment and preclinical experimental design.

The present evaluation covered a limited range of developmental stages and tissues in mouse embryos and a single held-out genetic perturbation. Both *Gata4* KO validation files came from the same slide, and variation across training seeds was assessed on fixed target populations. Population-level predictions leave individual cell trajectories, lineage relationships and causal regulatory mechanisms unresolved. The transcriptional response to *Gata4* KO may reflect shifts in cell-type composition, changes within cell types or both. Independent specimens, additional species and systematic pharmacological perturbation data are needed to establish generalizability. Controlled ablations with external RNA data and branch-specific fine-tuning held fixed would help isolate the contribution of cross-task parameter sharing. Broader developmental atlases, multimodal spatial data and lineage measurements could support more detailed biological validation, alongside checks for agreement across software implementations such as those illustrated by Bio-Babel [26]. SCALER provides a methodological foundation for these studies of developing multicellular systems.

## 5. Methods

### 5.1. Overview of SCALER

SCALER generates a target cell population from a reference population under a specified biological condition. Its four prediction branches address three tasks spanning temporal extrapolation of embryonic gene expression, spatiotemporal interpolation and extrapolation of tissue development, and prediction of responses to genetic perturbations (Figure 2).

Each cell is represented by principal component (PC) scores derived from gene expression profiles and, for spatial prediction tasks, normalized 3D coordinates. The model also incorporates source-cell embeddings from the frozen SE-600M encoder and is conditioned on developmental stages, elapsed time and genetic perturbation information. Branch-specific input adapters project the inputs into a common feature space. The shared Transformer processes these representations through cross-attention and latent self-attention. Branch-specific velocity heads then estimate the rates of change in cell states under the target condition.

During training, SCALER combines optimal transport with conditional flow matching to learn population dynamics from unpaired observations. Probabilistic couplings between source and target populations determine the sampling probabilities of training cell pairs. The four branches are jointly trained using objectives for velocity prediction, population distributions, gene expression responses and, where applicable, spatial organization. After joint training, we freeze the shared backbone and independently fine-tune the input adapter and velocity head of each branch.

For model-based predictions, SCALER numerically integrates the learned conditional velocity field starting from measured source-cell states. When source-relative reconstruction is used, SCALER decodes predicted changes in the expression representation and adds them to measured source-cell expression profiles. For flow-based spatial predictions, SCALER jointly integrates gene expression representations and spatial coordinates. The spatial branches return a gene expression profile and its corresponding 3D coordinates for each predicted cell.

### 5.2. Prediction tasks and reference data

We formulate virtual embryo prediction as the conditional generation of cell population distributions. Given a reference cell population S and a target biological condition *c*, SCALER predicts the target distribution 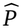 as

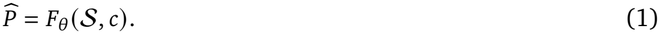

Here, *F*_*θ*_ denotes the SCALER prediction map parameterized by *θ*, and *c* specifies the tissue, measurement modality, target developmental stage and genotype. Each cell is represented by a gene expression vector **x** and, where spatial measurements are available, a 3D coordinate vector **r**. SCALER predicts the distribution of gene expression for T1 and the joint distribution of gene expression and 3D cell coordinates for T2 and T3. Table 1 summarizes the target conditions, reference populations used for prediction and model outputs across the five held-out conditions.

**Table 1.** Prediction tasks, target conditions and reference populations.

| **Task** | **Prediction setting** | **Target condition** | **Inference reference** | **Model output** |
|---|---|---|---|---|
| T1 | Temporal extrapolation | E10.5 WT embryo | E8.5 and E9.5 WT embryos | Gene expression |
| T2 | Heart interpolation | E8.5 WT heart | E8.25 and E8.75 WT hearts | Gene expression and 3D coordinates |
| T2 | Heart extrapolation | E10.5 WT heart | E8.25, E8.75 and E9.5 WT hearts | Gene expression and 3D coordinates |
| T2 | Early-embryo interpolation | E7.5 WT early embryo | E7.25 and E8.0 WT embryos | Gene expression and 3D coordinates |
| T3 | Genetic perturbation | E8.75 *Gata4* KO heart | E8.75 WT heart | Gene expression and 3D coordinates |

#### VEC 2026 datasets

The reference and target RNA profiles for T1 were obtained from single-cell multiome assays of heart-centered embryonic dissections. Spatial transcriptomic profiles were generated using 3D MERFISH [9, 14]. The embryonic RNA and cardiac spatial datasets contain measurements for 32,285 and 500 genes, respectively. For the early-embryo spatial dataset, we retained the 498 genes shared across all measured developmental stages. Figure 4 summarizes the dataset composition and evaluation splits. Measured target cells were excluded from model training and prediction inputs and used exclusively for scoring.

#### External RNA datasets

For T1 fine-tuning, we retained 177,667 cell records from seven external WT mouse single-cell or single-nucleus RNA datasets after filtering by sample source, developmental stage and genotype (Table 2). These records span developmental stages E8.75–E18.5, including stages later than the E10.5 prediction target for T1. They provide additional supervision for modeling gene expression changes across developmental stages and for within-stage denoising. All spatial prediction branches were trained exclusively on VEC 2026 data.

**Table 2.** External WT mouse RNA datasets for T1 fine-tuning.

| **Dataset** | **Developmental stages** | **Retained cell records** |
|---|---|---|
| ExtendedMouseAtlas [19] | E9.0, E9.25 | 48,000 |
| GSE126128 [12] | E9.25 | 11,604 |
| GSE150817 [17] | E14.5, E16.5, E18.5 | 23,343 |
| GSE230531 [35] | E14.5, E16.5 | 24,380 |
| GSE252341 [2] | E9.5 | 10,340 |
| GSE293814 [2] | E9.5 | 12,000 |
| JAX2024 [32] | E8.75, E9.0, E9.25, E9.5 | 48,000 |
| **Total** | **14 dataset–stage groups** | **177,667** |

### 5.3. Cell representations and shared architecture

SCALER integrates assay-specific cell representations and biological conditioning within a shared Transformer architecture. Branch-specific input adapters and velocity heads accommodate differences in gene coverage, measurement modality and prediction targets.

#### Expression representation

We standardize gene identifiers and harmonize gene ordering within each assay. We use the nonnegative, log-normalized expression values supplied by VEC 2026. For each assay, we select input genes by expression variance across WT training cells and fit a principal component analysis (PCA) encoder to the training data.

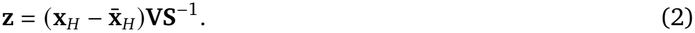

Here, *H* denotes the selected gene set, **x**_*H*_ is the expression vector restricted to *H*, and 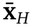 is its training-set mean. The matrix **V** contains the PCA loadings, and **S** is diagonal with the lower-bounded PC standard deviations. We project external RNA profiles using the encoder fitted to the VEC 2026 RNA training data.

#### Spatial normalization and alignment

We establish a common spatial reference frame using training specimens. For each sample, we center the coordinates, normalize them by the root-mean-square radius and align the orientation using spatial expression patterns of shared genes.

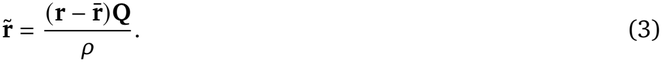

Here,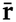 is the sample centroid, *ρ* is the root-mean-square radius and **Q** is the orientation transform relative to the training reference. These transformations preserve the pairing between gene expression profiles and spatial coordinates. We retain sample-specific scales for spatial reconstruction.

#### Cellular states and biological conditioning

SCALER separates the evolving cell state from fixed conditioning features. Equation (4) defines the initial cell state **s**_0_ and conditioning features **h**.

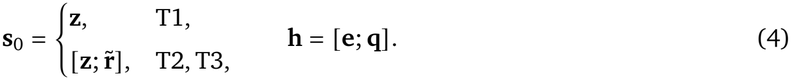

Brackets with a semicolon denote vector concatenation. We obtain the source-cell embedding **e** from the frozen STATE SE-600M encoder after mapping mouse genes to its vocabulary using mouse–human orthology [1]. The biological condition vector **q** encodes the source and target developmental stages, elapsed developmental time, KO status and the representation of the perturbed gene.

For genetic perturbation prediction, SCALER fits a ridge regression map between RNA and spatial gene representation spaces using genes measured in both assays. The map provides a spatial conditioning descriptor for a perturbed gene with an available RNA representation, including genes absent from the spatial gene panel. The conditioning features **h** remain fixed during numerical integration.

#### Shared conditional architecture

Each branch uses an input adapter to project the current cell state, integration time and conditioning features into a common feature space. Learned latent queries aggregate information from feature tokens and a condition token through cross-attention [20]. A shared Transformer backbone processes the resulting representations [42]. Each block uses pre-layer normalization (Pre-LN) [45], applying normalization before multi-head self-attention across each cell’s latent tokens and before the feed-forward sublayer.

Mean pooling and layer normalization precede the branch-specific velocity heads. All heads predict velocities in the gene expression representation. The T2 and T3 heads also predict velocities in normalized spatial coordinates. The two T2 branches use a common task embedding and separate input adapters and velocity heads. Figure 7 shows the shared backbone and branch-specific components.

**Figure 7.**
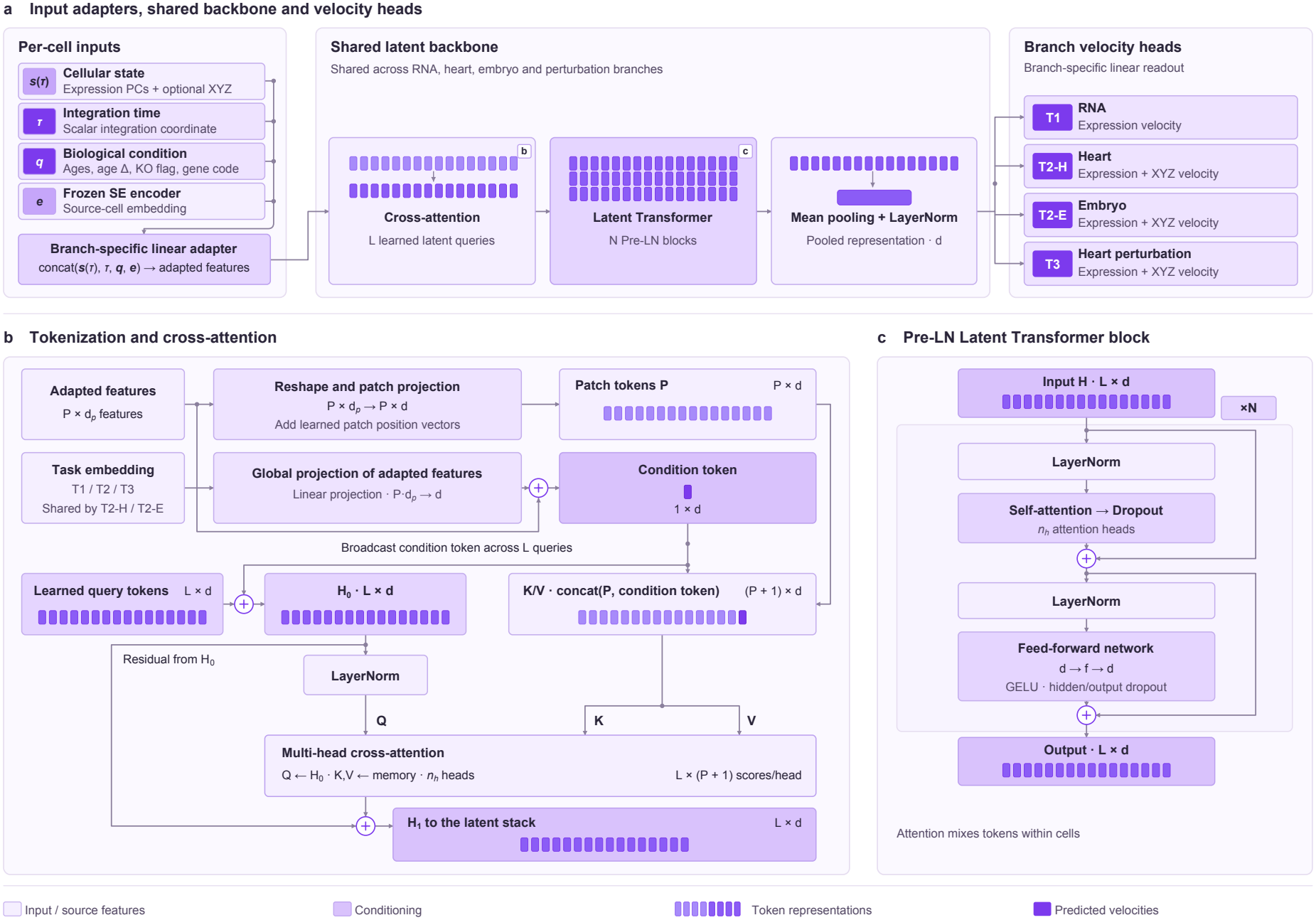
Shared conditional velocity network. **a**, Branch-specific input adapters and velocity heads with a shared Transformer backbone. **b**, Feature tokenization and conditional cross-attention. **c**, Transformer block with pre-layer normalization (Pre-LN), self-attention and feed-forward sublayers [45]. GELU denotes Gaussian error linear unit. In the attention schematic, Q, K and V denote query, key and value, respectively. T2-H and T2-E denote the heart and early-embryo branches, respectively.

### 5.4. Learning from unpaired cell populations

Developmental and perturbation datasets typically provide snapshots of cell populations without explicit cell-to-cell correspondence. SCALER combines optimal transport with conditional flow matching to learn transitions between cell population distributions across developmental stages and genetic conditions.

#### Optimal transport

For VEC 2026 training, source and target populations are drawn from different developmental stages within the same assay or from stage-matched WT and KO samples. For each batch, we compute squared Euclidean costs between all source and target cells in the model state space and normalize them by the mean cost in the batch. The RNA branch uses expression PC scores. The spatial branches also use normalized 3D coordinates. We solve the entropically regularized balanced optimal transport problem using the Sinkhorn algorithm [11, 40] and sample training pairs with replacement according to the resulting coupling.

#### Conditional flow matching

For each source–target pair (**s**_0_, **s**_1_) sampled from this coupling, we construct an intermediate training state by linear interpolation between the endpoints with additive Gaussian noise. The target velocity is the displacement from the source to the target [25, 40].

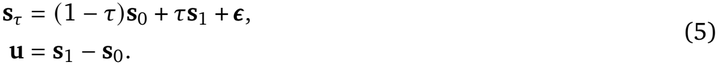

Here, *τ* denotes the normalized integration variable, and *ϵ* is zero-mean Gaussian noise with a standard deviation of 0.5 in each component. The model predicts **u** from the intermediate state **s**_*τ*_, integration variable *τ* and fixed conditioning features **h** derived from the source cell and the specified biological condition.

#### Conditional velocity field

The learned velocity field defines an ordinary differential equation for the evolving cell state **s**(*τ*), initialized at **s**_0_.

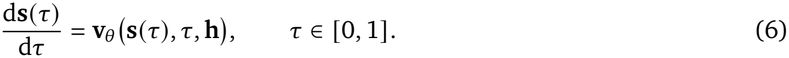

The velocity network **v**_*θ*_ comprises the shared Transformer backbone and the active branch’s input adapter and velocity head. The field specifies rates of change in gene expression representations and, in the spatial branches, normalized 3D coordinates. The conditioning features **h** encode developmental stage and elapsed biological time. The variable *τ* parameterizes progress along the model’s integration path. The resulting transitions describe condition-dependent changes in cell population distributions.

### 5.5. Model training and optimization

SCALER learns conditional velocity fields using 14 distinct loss terms across four prediction branches. Table 3 summarizes the training objectives and the tasks to which they apply.

**Table 3.** Training objectives of SCALER. MSE, mean squared error. MMD, maximum mean discrepancy.

| **Category** | **Loss term** | **Definition** | **Tasks** |
|---|---|---|---|
| Velocity | State velocity | MSE between predicted and target state velocities | All |
|  | Coordinate velocity | MSE between predicted and target coordinate velocities | T2, T3 |
| Population | Mean matching | MSE between population mean vectors | All |
|  | Covariance matching | Elementwise MSE between covariance matrices | All |
|  | Expression MMD | Squared MMD between expression distributions | All |
|  | Sliced Wasserstein | Mean squared difference between sorted one-dimensional projections | All |
|  | Local statistics | Discrepancy in local cell fractions, weighted means and variances | All |
| Response | Response direction | Cosine distance between predicted and measured mean expression responses | All |
|  | Response magnitude | Relative squared error between standardized expression responses | All |
| Spatial | Tissue geometry | MSE between sorted intercellular distances | T2, T3 |
|  | Cross-covariance | Elementwise MSE between expression–coordinate cross-covariance matrices | T2, T3 |
|  | Joint MMD | Squared MMD between joint expression–coordinate distributions | T2, T3 |
|  | Neighborhood MMD | Squared MMD between distributions of distance-weighted neighborhood expression means | T2, T3 |
| External RNA | Expression velocity | Velocity MSE over observed expression components of external WT RNA pairs | T1 |

#### Velocity supervision

For each pair sampled from the transport coupling, we compare the predicted velocity 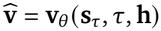with the target velocity **u** in Equation (5) using mean squared error (MSE).

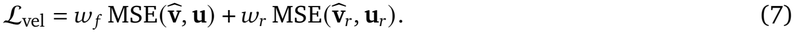

The weights *w*_*f*_ and *w*_*r*_ scale full-state and coordinate velocity supervision, respectively. The subscript *r* denotes the spatial coordinate components. The second term applies to the spatial branches.

#### Population distribution matching

We match population means and covariances in the model state space, which includes normalized coordinates for the spatial branches. In expression space, we compare distributions using squared MMD with radial basis function kernels at multiple bandwidths [18] and squared sliced Wasserstein distance. We match local cell fractions, means and variances by weighting cells according to their distances from reference points in expression space.

#### Expression response

Let *Z*_0_, *Z* and 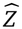 denote the source, measured target and predicted target expression PC scores, respectively. The measured and predicted mean responses are 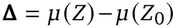 and 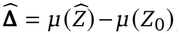, where *µ* is the population mean.

We compare response directions using cosine distance. For near-zero measured responses, we use the mean squared components of the predicted response. To compare response magnitudes, we standardize both responses using lower-bounded target-batch standard deviations. We divide the MSE between the standardized responses by the mean square of the standardized measured response, with a lower bound on the denominator.

#### Spatial organization

For T2 and T3, we match sorted intercellular distances to constrain tissue geometry and expression–coordinate cross-covariances to capture associations between molecular states and spatial positions. Joint MMD compares the predicted and measured joint distributions after rescaling expression and coordinates separately and concatenating them. Neighborhood MMD compares distributions of distance-weighted neighborhood expression means.

#### Total loss

The auxiliary objective combines losses for population distribution, expression response and spatial organization. Each component is a weighted sum of the terms in its category.

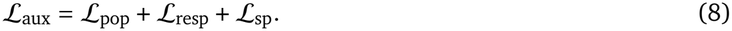

Let *Y* denote the target batch of expression PC scores and, for the spatial branches, normalized 3D coordinates. For T1, ℒ_sp_ = 0. We obtain *Ŷ*_end_ by extrapolating from the intermediate training state using the predicted velocity. We obtain *Ŷ*_int_ by integrating the velocity field from the measured source-cell state with the explicit midpoint method. We evaluate the auxiliary objective in Equation (8) against the same measured target batch *Y* at the two predicted endpoints, yielding ℒ_end_ and ℒ_int_, respectively.

The total loss for each branch at training update *k* is

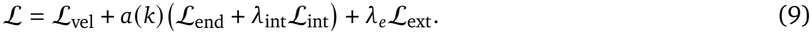

The scheduling coefficient *a*(*k*) is zero during warm-up, rises linearly to one and stays at one for the remainder of each training stage. Velocity supervision remains active throughout training. The coefficient *λ*_int_ weights the auxiliary loss at the integrated endpoint. For T1, *λ*_*e*_ weights the external RNA expression velocity loss ℒ_ext_ when external supervision is enabled.

#### Training strategy

We jointly optimize the shared Transformer backbone and branch-specific components with balanced sampling across source–target condition pairs within each branch. We average the losses of the cardiac and early-embryo branches for T2 and weight the three task losses equally.

From the joint-training checkpoint, we freeze the backbone and independently fine-tune the input adapter and velocity head of each branch. T1 receives additional supervision from external WT RNA profiles. The spatial branches use VEC 2026 data exclusively. Both stages use AdamW [27] with learning-rate warm-up, cosine decay, gradient clipping, mixed-precision computation and an exponential moving average of model parameters. The final model combines the shared backbone with the four fine-tuned branches.

### 5.6. Prediction and reconstruction

After training, SCALER generates target cell populations under specified developmental or genetic conditions. Predictions from the learned conditional velocity field are reconstructed as gene expression profiles and, for spatial tasks, 3D cell coordinates. Task-specific reference data inform refinement where applicable.

#### Numerical integration

For model-based predictions, SCALER integrates the conditional velocity field in Equation (6) from the measured source-cell state **s**_0_ over *τ* ∈ [0, 1] using the explicit midpoint method. The conditioning features **h** remain fixed throughout integration, which updates expression PC scores and, in the spatial branches, normalized 3D coordinates.

#### Source-relative expression reconstruction

Where applicable, SCALER reconstructs target expression by adding decoded changes to measured source-cell expression profiles. We scale the population mean change and each cell’s deviation from that mean separately.

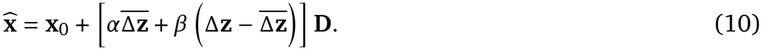

Here, **x**_0_ is the measured source-cell expression profile, Δ**z** is the clipped difference between the endpoint and source expression PC scores, and 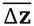 is the mean of these changes across the sampled reference population. The coefficients *α* and *β* scale the population mean change and the cell-specific deviation, respectively. The assay-specific ridge regression decoder **D** maps the scaled changes to gene space. We clip negative reconstructed values to zero. Where enabled in the RNA branch, we adjust reconstructed library sizes toward those of the paired source cells.

#### Spatial reconstruction

For flow-based spatial predictions, we rescale the predicted coordinates using tissue scales estimated from the training data. Where applicable in KO prediction, we add predicted spatial displacements to reference cell positions. Gene expression profiles and spatial coordinates remain paired throughout postprocessing.

#### Inference-time refinement

With model parameters fixed, SCALER leverages task-specific WT reference data to refine cell population composition, gene expression distributions and, where applicable, spatial organization. These refinements incorporate developmental and transcriptional patterns from available reference populations to improve the biological consistency of predictions without additional model training.

SCALER returns a cell-by-gene expression matrix for T1. For T2 and T3, each predicted expression profile is paired with its 3D cell coordinates.

### 5.7. Benchmark evaluation and scoring

To assess predictive performance across developmental and genetic perturbation conditions, we benchmarked SCALER against five existing methods using task-specific metrics. These metrics quantify agreement between predicted and measured cell populations in gene expression, transcriptional responses and, where applicable, spatial organization. We calibrated the individual metrics and aggregated them into condition and task scores.

#### Comparison methods

We generated predictions using the final checkpoints of the five task-adapted baseline methods. Each branch was trained independently, with external WT RNA data incorporated during part of the training for the RNA branch.

#### Expression metrics

For E10.5 expression extrapolation, we compared predicted and measured expression distributions using MMD [18] in a PCA space fitted to the measured target profiles for evaluation. We used gene-pair variograms to assess gene co-expression structure. For differential expression recovery, we ranked genes by their predicted expression changes relative to the reference population. We compared the highest- and lowest-ranked gene sets with the observed upregulated and downregulated sets of the same sizes, respectively. We assessed agreement in response direction separately.

#### Spatial metrics

We quantified tissue size as the logarithm of the ratio of the predicted to the measured root-mean-square radius. To assess tissue shape, we normalized pairwise intercellular distances by each tissue’s own root-mean-square radius and compared their distributions. We averaged gene expression in 15-cell neighborhoods comprising the focal cell and its nearest spatial neighbors. We compared the resulting distributions between predicted and measured tissues using MMD. For spatial occupancy, we aligned and rescaled the point clouds, mapped them to a common voxel grid and calculated the Dice coefficient for the occupied voxels.

#### Task-specific scoring

We combined metrics using the task-specific weights in the VEC 2026 scoring specifications. For T1, the evaluation focused on differential expression recovery, response direction, expression-distribution MMD and gene-pair variogram error. For T2, molecular and spatial metrics contributed equally, with spatial evaluation encompassing tissue shape, tissue size, spatial occupancy and neighborhood expression. For T3, differential expression recovery, response direction and response magnitude carried most of the weight. Response magnitude was evaluated relative to the same stage-matched WT heart reference for both predicted and measured populations.

#### Calibration and aggregation

Raw metrics were calibrated using condition-specific floor and ceiling anchors [14], with absolute values applied to two-sided metrics and their anchors. Weighted sums of calibrated metrics were scaled to condition scores on a 0–100 scale. The T1 score was based on E10.5 expression extrapolation. T2 and T3 scores were averaged across the three spatial prediction conditions and the two *Gata4* KO files, respectively. The local aggregate score was the sum of the three task scores, with a maximum of 300 points. Means and sample standard deviations were computed across three training seeds using the same measured target populations for evaluation.

For the final-phase leaderboard, the team aggregate used the best recorded score on each board and summed the T1 score, the mean of the two T2 board scores and the T3 score.

## Data and code availability

Access arrangements differ for VEC 2026 data, publicly archived RNA datasets and the SCALER source code.

## Data availability

The VEC 2026 organizers provided the single-cell RNA profiles and 3D spatial transcriptomic data from mouse embryos analyzed in this study. Training data are available to registered participants through the official VEC 2026 data portal, and eligible participants may request access to the validation data during the final test phase, subject to the challenge rules.

External WT mouse RNA datasets used to fine-tune the T1 branch are listed in Table 2. The Gene Expression Omnibus (GEO) accessions are GSE126128, GSE150817, GSE230531, GSE252341 and GSE293814, with GSE109247 providing the E14.5 data used alongside GSE150817. ExtendedMouseAtlas is available in ArrayExpress under accession E-MTAB-11763. For JAX2024, WT embryo expression matrices and cell metadata were obtained from the mouse prenatal development atlas of C. Qiu et al. [32] (GEO accessions GSE186069 and GSE228590).

## Code availability

Readers may contact either corresponding author to request access to the code or to discuss collaboration.

## Acknowledgments

We are grateful to Drs. Qingquan Zhang and Neil Chi for generating the VEC 2026 datasets and to the challenge organizers for providing the evaluation framework.

